# Engram neurons retain a causal role in memory retrieval for up to one year

**DOI:** 10.64898/2026.11.27.769755

**Authors:** Asim J. Rashid, Ali Golbabaei, Sheena A. Josselyn, Paul W. Frankland

**Author notes:** Correspondence to: Sheena A. Josselyn or Paul W. Frankland. These authors contributed equally to this work (Asim J. Rashid, Ali Golbabaei).

## Abstract

Neural representations change over time, raising questions about how memories persist. Using activity-dependent tagging, we labeled neurons recruited during fear learning and examined their contribution to memory across extended retention intervals. Optogenetic inhibition and activation revealed that amygdala and hippocampal engram neurons retain a causal role in memory expression for up to one year, even as the neural circuits supporting memory evolve over time.

## Main text

Longitudinal calcium imaging studies tracking the same neuronal populations over time have revealed that neural representations of the same experience can drift, even when behavior remains stable^1-6^. Engram studies, meanwhile, indicate that memories are encoded in specific neuronal ensembles that support later retrieval^7-11^. These findings raise an important question: as neural representations change over time, do the neurons recruited during initial learning retain their causal role in memory retrieval?

A key advantage of engram approaches is that activity-defined neuronal ensembles can be causally manipulated to evaluate their necessity^12^ and sufficiency^13^ for memory retrieval. However, these manipulations are typically performed within days of tagging and rarely over the extended timescales across which representational drift has been characterized. Here, we used activity-dependent tagging and optogenetic manipulation to test whether neurons activated during learning retain a causal role in memory retrieval up to one year later. If these neurons retain their functional relevance, inhibiting their activity during natural retrieval should impair recall, whereas activating them in the absence of natural retrieval cues should be sufficient to drive memory expression, even one year after learning.

We first examined the reactivation of lateral amygdala (LA) neuronal ensembles tagged during auditory fear conditioning. In adult Fos-TRAP2 mice^14^, we injected a Cre-dependent fluorescent reporter (AAV_DJ_-EF1α-DIO-eYFP) into the LA and administered 4-hydroxytamoxifen (4-OHT) during training to permanently label neurons activated by tone–shock pairings. Memory was tested 3 days, 3 months, 6 months or 1 year later by presenting the tone in a different context (**Fig. 1a, upper** and **Extended Data Fig. 1**). At every retention interval, freezing increased during tone presentation relative to the pre-tone period, indicating that the auditory fear memory remained accessible even one year after learning (**Fig. 1b**). However, tone-evoked freezing was reduced at one year relative to three days, indicating some weakening of memory expression over time.

**Figure 1.**
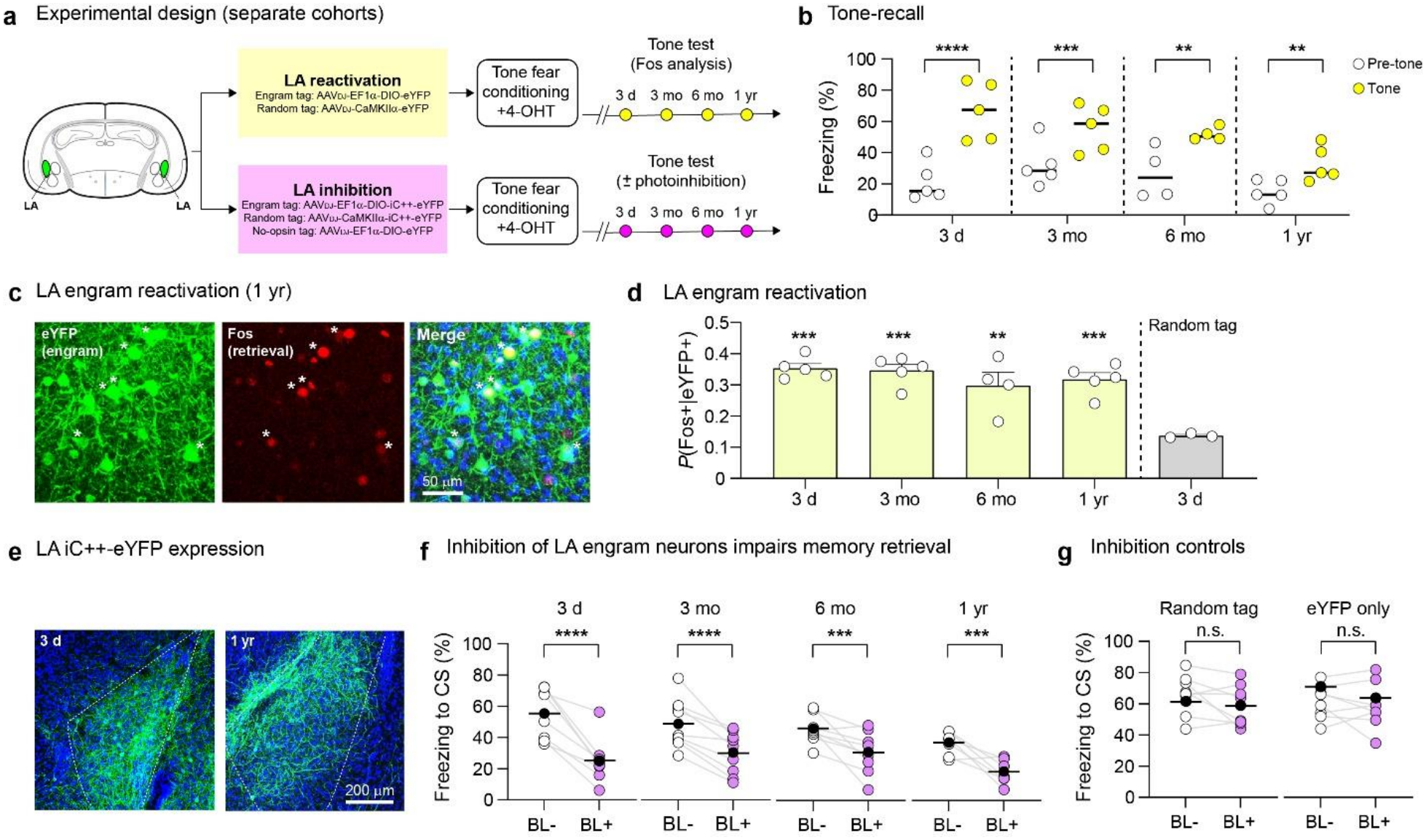
Lateral amygdala engram neurons remain necessary for memory retrieval for up to one year. **a**, Experimental design. For engram reactivation, TRAP2 mice received bilateral LA injections of AAV_DJ_-EF1α-DIO-eYFP and underwent auditory fear conditioning followed by 4-OHT administration to tag training-activated neurons. Separate cohorts underwent tone-evoked retrieval in a distinct context 3 d, 3 mo, 6 mo or 1 yr later, followed by Fos immunostaining. Control mice received AAV_DJ_-CaMKIIα-eYFP to label LA principal neurons independently of training activity. For engram inhibition, TRAP2 mice received AAV_DJ_-EF1α-DIO-iC++-eYFP and underwent the same tagging procedure. Control mice received AAV_DJ_-CaMKIIα-iC++-eYFP to express iC++ in randomly labeled LA principal neurons or AAV_DJ_-EF1α-DIO-eYFP to label training-activated neurons without expressing an opsin. At each retention interval, mice received two tone presentations, one with blue-light (BL) photostimulation to inhibit tagged neurons (BL+) and one without (BL−), in counterbalanced order. **b**, Pre-tone and tone-evoked freezing across retention intervals (two-way repeated-measures ANOVA: delay, F(3,15) = 3.34, P < 0.05; tone, F(1,15) = 95.63, P < 0.0001; interaction, F(3,15) = 4.71, P < 0.05). Holm-adjusted comparisons confirmed increased freezing during tone presentation at every delay (3 d: t(15) = 8.19, P < 0.001; 3 mo: t(15) = 4.21, P < 0.01; 6 mo: t(15) = 4.07, P < 0.01; 1 yr: t(15) = 3.21, P < 0.01). Tone-evoked freezing was lower at 1 yr than at 3 d (t(15) = 3.52, P < 0.05). Sample sizes: 3 d, n = 5; 3 mo, n = 5; 6 mo, n = 4; 1 yr, n = 5. **c**, Representative LA images at 1 yr showing training-tagged neurons (eYFP, green), retrieval-induced Fos (red) and DAPI (blue). Asterisks indicate eYFP^+^Fos^+^ neurons. Scale bar, 50 µm. **d**, Proportion of training-tagged neurons expressing Fos during retrieval (*P*(Fos^+^|eYFP^+^)). Reactivation did not differ across retention intervals (one-way ANOVA, F(3,15) = 1.00, P = 0.421) but exceeded that of randomly labeled neurons (control, n = 3; Dunnett’s comparisons: 3 d, t(17) = 5.78, P < 0.001; 3 mo, t(17) = 5.60, P < 0.001; 6 mo, t(17) = 4.11, P < 0.01; 1 yr, t(17) = 4.83, P < 0.001). Sample sizes for engram-tagged groups are as in b. Error bars indicate SEM. **e**, Representative LA images showing iC++-eYFP expression 3 d and 1 yr after tagging. Scale bar, 200 µm. **f**, Tone-evoked freezing with (BL+) and without (BL−) photostimulation across retention intervals (two-way repeated-measures ANOVA: delay, F(3,30) = 2.31, P = 0.10; photostimulation, F(1,30) = 96.82, P < 0.001; interaction, F(3,30) = 2.45, P = 0.083). Holm-adjusted comparisons revealed reduced freezing during BL+ at every delay (3 d: t(30) = −7.04; 3 mo: t(30) = −4.99; 6 mo: t(30) = −3.68; 1 yr: t(30) = −4.02; all P < 0.001). Sample sizes: 3 d, n = 8; 3 mo, n = 10; 6 mo, n = 9; 1 yr, n = 7. **g**, BL photostimulation did not significantly alter freezing in mice expressing iC++-eYFP in randomly labeled LA principal neurons (n = 8) or eYFP alone in training-tagged neurons (n = 8) (two-way repeated-measures ANOVA: group, F(1,14) = 0.19, P = 0.67; photostimulation, F(1,14) = 2.74, P = 0.12; interaction, F(1,14) = 0.63, P = 0.44). Black horizontal bars indicate group means in b, f and g. Each n represents an individual mouse.

Ninety minutes after testing, brains were collected and processed for c-Fos to assess reactivation of LA engram neurons during natural recall (**Fig. 1c**). Reactivation rates remained remarkably stable across retention delays, with approximately one-third of the original LA engram neurons reactivated even one year after encoding (**Fig. 1d**). To determine whether this reflected preferential recruitment of the encoding ensemble, we included a control group in which LA principal neurons were labeled with AAV_DJ_-CaMKIIα-eYFP, independently of their activity during training. Viral titers were adjusted to match the size of the randomly labeled and engram-tagged populations, and these mice were tested at the 3-day retention delay. Reactivation was substantially higher in engram-tagged than in randomly labeled LA neurons, indicating that the original encoding-tagged ensemble retained a privileged relationship with memory retrieval.

To determine whether these tagged neurons retained a causal role in memory retrieval over extended retention intervals, we next selectively inhibited LA engram neurons during recall (**Fig. 1a, lower**). We injected a Cre-dependent inhibitory opsin (AAV_DJ_-EF1α-DIO-iC++) into the LA of Fos-TRAP2 mice and permanently labeled neurons activated during training with 4-OHT, allowing their activity to be suppressed at the same post-training retention delays examined above (**Fig. 1e**). During testing, mice were presented with two tones, with photostimulation delivered during one tone to inhibit tagged LA neurons (order counterbalanced across mice). Inhibition reduced tone-evoked freezing at all retention intervals (**Fig. 1f**), indicating that LA engram neurons contribute to memory expression up to one year after training. The magnitude of impairment did not differ significantly across delays, consistent with a sustained causal contribution to memory retrieval.

We performed additional control experiments at the 3-day retention interval to rule out alternative explanations for the photostimulation-induced reductions in freezing (**Fig. 1g**). Inhibiting a randomly labeled population of LA neurons, matched in size to the encoding-tagged population, did not alter freezing, indicating that the impairment depended on targeting neurons recruited during learning. Similarly, photostimulation reduced freezing in mice expressing the inhibitory opsin but not in control mice lacking opsin expression, excluding nonspecific effects of illumination. Finally, histological analyses confirmed robust opsin expression in tagged LA neurons even one year after training. The behavioral effect of inhibition at this delay further demonstrated that these neurons remained responsive to optogenetic manipulation.

The preceding results indicate that engram neurons can retain a causal role in memory expression for up to one year. To test the generality of this finding, we next asked whether activation of hippocampal engram neurons could drive memory expression over similarly extended intervals. We took advantage of infantile amnesia, in which memories formed during early development are rapidly forgotten^15^. TRAP2-ChR2 mice underwent contextual fear conditioning at postnatal day 17 (P17) and were tested in a different context 1 month, 3 months, 6 months or 1 year later (**Fig. 2a–b**). In this alternate context, mice exhibited low levels of freezing. However, photostimulation of tagged dentate gyrus (DG) engram neurons increased freezing at every retention interval (**Fig. 2c**). This effect persisted even one year after training, with no significant decline in the magnitude of photostimulation-induced freezing across delays. As a control, a separate group of P17 mice underwent activity-dependent tagging while remaining in their home cage and was tested one month later. Photostimulation of these home-cage-tagged DG neurons did not increase freezing (**Fig. 2d**), indicating that the behavioral effect depended on activation of neurons recruited during learning rather than nonspecific activation of developmentally tagged DG neurons. Together, these findings indicate that DG neurons recruited during infant learning retain the capacity to drive memory expression for up to one year, despite the extensive structural and functional maturation of hippocampal circuits during this period^16,17^.

**Figure 2.**
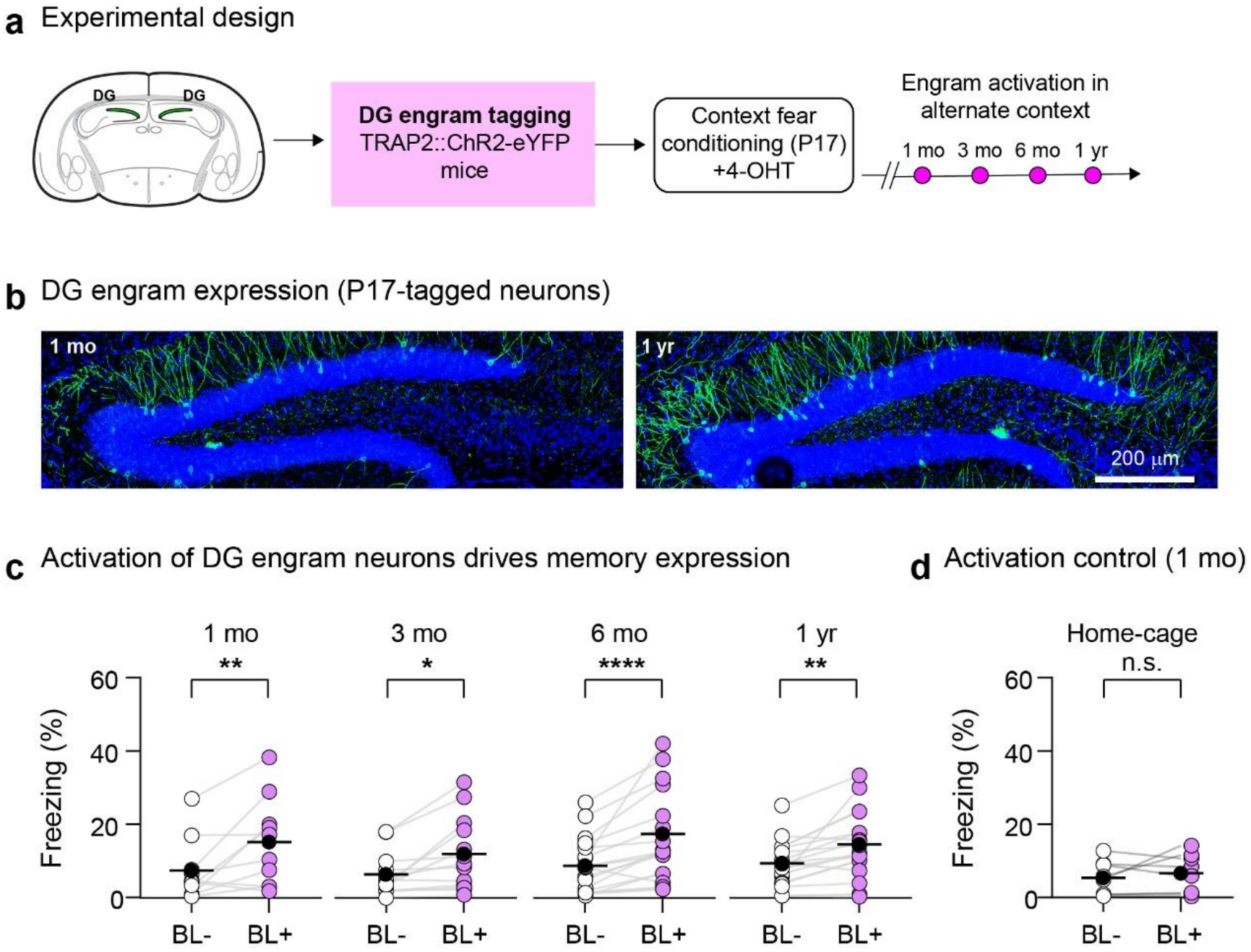
Dentate gyrus engram neurons tagged during infancy can drive memory expression for up to one year. **a**, Experimental design. TRAP2 × ChR2-eYFP mice underwent contextual fear conditioning at postnatal day 17 (P17), followed by 4-OHT administration to tag training-activated DG neurons with ChR2(H134R)-eYFP. Separate cohorts were tested in a distinct context 1 mo, 3 mo, 6 mo or 1 yr later. During the 8-min test, tagged neurons received BL photostimulation for 4 min, allowing comparison of freezing with (BL+) and without (BL−) photostimulation. **b**, Representative images showing ChR2-eYFP expression in DG neurons 1 mo and 1 yr after tagging. Scale bar, 200 µm. **c**, Freezing during BL− and BL+ periods across retention intervals (two-way repeated-measures ANOVA: delay, F(3,56) = 0.85, P = 0.47; photostimulation, F(1,56) = 36.91, P < 0.001; interaction, F(3,56) = 0.76, P = 0.52). Holm-adjusted comparisons revealed increased freezing during BL+ at every delay (1 mo: t(56) = 2.88, P = 0.017; 3 mo: t(56) = 2.39, P = 0.024; 6 mo: t(56) = 4.62, P < 0.001; 1 yr: t(56) = 2.59, P = 0.024). Sample sizes: 1 mo, n = 10; 3 mo, n = 13; 6 mo, n = 19; 1 yr, n = 18. **d**, BL photostimulation of DG neurons tagged in the home cage did not increase freezing (paired t-test, t(7) = 0.83, P = 0.43; n = 8). Black horizontal bars indicate group means in **c** and **d.** Each n represents an individual mouse.

Together, these findings provide convergent causal evidence, using both inhibition and activation approaches, that engram neurons retain a role in memory retrieval across brain regions and developmental stages. Strikingly, this functional relevance persists for up to one year after learning—approximately half the lifespan of a laboratory mouse.

At first glance, the persistence of an encoding-defined engram may appear difficult to reconcile with representational drift, in which the neuronal populations representing the same experience progressively change over time^2,6^. However, these observations need not be incompatible. Whereas longitudinal imaging studies characterize how neuronal representations change over time, engram approaches isolate neurons recruited during a specific learning event and ask whether those neurons retain a privileged relationship with the resulting memory. Population-level drift does not imply that all neurons change to the same extent, nor does it establish that neurons recruited during initial learning lose their functional relationship with the memory.

Indeed, representational drift is heterogeneous at the single-cell level, with some neurons changing substantially over time while others remain comparatively stable^18,19^. Strikingly, properties associated with this stability overlap with those implicated in engram allocation. CA1 neurons with elevated Fos expression form strongly correlated assemblies and exhibit more reliable and stable spatial tuning across days than neurons with lower Fos expression, while disrupting Fos function reduces this stability^19^. This is especially relevant because activity-dependent Fos expression provides the biological basis for many contemporary engram-tagging approaches, including the TRAP2 strategy used here. Intrinsic excitability provides a complementary link. More excitable CA1 place cells exhibit less representational drift^18^, while elevated excitability is also a principal determinant of neuronal allocation to an engram during learning^20^. Together, these observations suggest a potential reconciliation between engram persistence and representational drift: neurons preferentially allocated to engrams may constitute a relatively stable subpopulation embedded within a broader representation that continues to change over time.

Importantly, persistence of an engram does not imply stasis. Engram organization can change after encoding through both experience-dependent and experience-independent processes, and such changes may contribute to memory updating, generalization, forgetting and systems-level reorganization^21-24^. Our findings accommodate this dynamic view. They do not require that every neuron initially recruited during learning remains part of an unchanged representation; indeed, only a fraction of the original LA ensemble was reactivated during natural recall. Our results instead establish that neurons recruited at encoding can retain a privileged causal relationship with memory expression over exceptionally long periods, without requiring that the underlying representations remain unchanged.

## Methods

### Mice

For LA engram-tagging experiments, homozygous Fos2A-iCreERT2 (TRAP2) mice (Jackson Laboratory, stock no. 030323) were crossed with F1 offspring of C57BL/6NTac × 129S6/SvEvTac mice to generate offspring heterozygous for Fos2A-iCreERT2 on a 50% C57BL/6NTac, 50% 129S6/SvEvTac background.

For DG engram-tagging experiments, TRAP2 mice were crossed with Ai32 mice carrying a Cre-dependent ChR2(H134R)-eYFP reporter allele (Jackson Laboratory, stock no. 012569) to generate double-heterozygous TRAP2::ChR2 mice on a C57BL/6 background.

All mice were bred at The Hospital for Sick Children and group-housed (three to five per cage) in a temperature-controlled facility (approximately 23 °C, 50% relative humidity) under a 12-h light–dark cycle. Male and female mice were equally represented across experiments. Food and water were available ad libitum, and behavioral testing was conducted during the light phase. All procedures were approved by The Hospital for Sick Children Animal Care and Use Committee and followed guidelines of the Canadian Council on Animal Care and the US National Institutes of Health.

### Viral vectors

For LA engram tagging and reactivation analyses, mice received AAV_DJ_-EF1α-DIO-eYFP to label training-activated neurons. AAV_DJ_-CaMKIIα-eYFP was used to label LA principal neurons independently of training activity.

For LA engram inhibition, mice received AAV_DJ_-EF1α-DIO-iC++-eYFP to express the inhibitory opsin iC++ in training-activated neurons. Control vectors included AAV_DJ_-CaMKIIα-iC++-eYFP for activity-independent labeling of LA principal neurons, and AAV_DJ_-EF1α-DIO-eYFP as a no-opsin control.

All AAV_DJ_ vectors were produced in-house at titers of approximately 10^10^ viral genomes ml^−1^. AAV-EF1α-DIO-iC++-eYFP was provided by Karl Deisseroth (Stanford University). pAAV-EF1α-DIO-eYFP was obtained from Karl Deisseroth (Addgene plasmid no. 27056; RRID). AAV-CaMKIIα-iC++-eYFP and AAV-CaMKIIα-eYFP were generated in-house by subcloning iC++ or eYFP, respectively, into an AAV-CaMKIIα backbone.

### LA viral infusions

Mice underwent stereotaxic surgery at approximately 8 weeks of age (±3 d). Before surgery, mice received atropine sulfate (0.1 mg kg^−1^, i.p.), chloral hydrate (400 mg kg^−1^, i.p.) for anesthesia and meloxicam (4 mg kg^−1^, s.c.) for analgesia. Mice were secured in a stereotaxic frame, and lidocaine was applied topically to the incision site.

Bilateral craniotomies were made above the LA (coordinates relative to bregma: AP −1.3 mm, ML ±3.4 mm, DV −4.7 mm). Viral vectors were infused through glass micropipettes connected to Hamilton syringes via polyethylene tubing at 0.1 µl min^−1^. Micropipettes remained in place for 10 min after infusion.

Injection volumes were typically 0.6–1 µl per side. Because training-tagged ensembles comprised approximately 10–12% of LA neurons (range 5–16%), injection volumes for activity-independent labeling vectors were adjusted to achieve comparable labeling densities.

### Optical fiber implantation and photostimulation

Optical fibers were constructed in-house using 200-µm-diameter optical fiber (0.39 numerical aperture; Thorlabs, FT200EMT), cut, polished and secured in 1.25-mm zirconia ferrules (Thorlabs, CFLC230-10).

Fibers were implanted bilaterally above the LA or DG 3 d before behavioral testing. Implantation coordinates relative to bregma were LA: AP −1.3 mm, ML ±3.4 mm, DV −4.2 mm; DG: AP −2.2 mm, ML ±1.5 mm, DV −1.9 mm for P44 mice, and AP −2.1 mm, ML ±1.5 mm, DV −1.9 mm for older mice.

Photostimulation parameters for each experiment are described below.

### LA engram tagging, reactivation and inhibition

Mice underwent auditory fear conditioning 3 weeks after viral infusion, at approximately 11 weeks of age (±3 d). Following a 2-min baseline period, a 30-s tone (2.8 kHz, 80 dB) was presented which coterminated with a 2-s footshock (0.5 mA). Mice remained in the conditioning context for an additional 30-s, and were then returned to their home cage. Fifteen minutes after conditioning, mice received 4-OHT (Sigma-Aldrich, H7904-25MG; 50 mg kg^−1^, i.p.) in a separate room to tag training-activated neurons. A 4-OHT stock solution (10 mg ml^−1^) was prepared on the day of conditioning.

#### Engram reactivation

Separate cohorts expressing Cre-dependent eYFP were tested 3 d, 3 mo, 6 mo or 1 yr after conditioning. Retrieval was assessed in a distinct context with altered flooring, walls and scent. Following a 2-min habituation period, the conditioned tone was presented for 1 min. Ninety minutes after retrieval, mice were perfused, and LA sections were processed for Fos immunohistochemistry. Control mice expressing eYFP in randomly labeled LA neurons were tested and perfused 3 d after conditioning. Freezing was quantified automatically using FreezeFrame software.

#### Engram inhibition

Separate cohorts expressing Cre-dependent iC++-eYFP were tested at the same retention intervals. Following a 2-min baseline period in a distinct context, mice received two 1-min tone presentations, beginning 2 and 4 min after the start of the session, respectively. The tone presentations were separated by a 1-min no-tone interval, and the total tests session lasted 6 min. Blue-light photostimulation (473 nm, 10 mW) was delivered during one tone presentation (BL+), with the other tone presented without photostimulation (BL−). Presentation order was counterbalanced across mice. Control experiments included mice expressing iC++-eYFP in randomly labeled LA neurons and mice expressing eYFP without opsin, both tested 3 d after conditioning. Freezing was scored manually throughout the session from video recordings, and freezing during the BL− and BL+ tone presentations was compared.

### DG engram tagging and activation

TRAP2::ChR2 mice underwent contextual fear conditioning at P17. Mice were placed in conditioning context A for 5 min and received three footshocks (2 s, 0.5 mA) at 120, 150 and 180 s. Within 15 min of conditioning, mice received 4-OHT (25 mg kg^−1^, i.p.) to tag training-activated neurons.

Separate cohorts were tested 1 mo, 3 mo, 6 mo or 1 yr after conditioning in a distinct context, located in a different room with different walls and scent. During the 8-min test, mice underwent four consecutive 2-min epochs with alternating BL− and BL+ conditions (OFF–ON–OFF–ON). During BL+ epochs, blue light (473 nm, 1–2 mW) was delivered at 20 Hz using 15-ms pulses. Freezing was scored manually and averaged across BL− and BL+ epochs.

For control experiments, TRAP2::ChR2 mice received 4-OHT while in their home cage rather than following fear conditioning. The effects of DG photostimulation were assessed 1 mo later using the same testing protocol.

### Immunohistochemistry and confocal imaging

Mice were transcardially perfused with phosphate-buffered saline (PBS), followed by 4% paraformaldehyde. Brains were postfixed overnight in 4% PFA at 4 °C and sectioned coronally (50 µm) using a vibratome (Leica VT1200S).

Sections were blocked and permeabilized for 1 h at 4 °C in PBS containing 0.1% bovine serum albumin, 2% normal goat serum and 0.2% Triton X-100. Sections were incubated overnight at 4 °C with primary antibodies against Fos (rat anti-Fos, 1:2,500; Synaptic Systems, 226 017) and GFP (chicken anti-GFP, 1:1,000; Aves Labs, GFP-1020). Sections were subsequently incubated for 2 h at room temperature with Alexa Fluor 488-conjugated goat anti-chicken IgY (1:1,000; Invitrogen, A11039) and Alexa Fluor 568-conjugated goat anti-rat IgG (1:1,000; Invitrogen, A11077). Sections were counterstained with DAPI and mounted on gelatin-coated slides using Vectashield mounting medium (Vector Laboratories, H-1200).

Confocal z-stacks were acquired using Zeiss LSM 710 or LSM 880 Airyscan microscopes. Imaging parameters, including laser power, detector gain, pinhole diameter and detection filters, were held constant across experimental groups.

### Image quantification

For LA cell-counting experiments, every third coronal section along the anterior–posterior axis was collected, yielding approximately 10 sections per mouse. eYFP-positive and Fos-positive cells were manually counted in Fiji using images from three to five sections per mouse, and counts were averaged across images.

Mice were excluded if post hoc histological examination revealed off-target or insufficient viral expression (less than 5% of DAPI-labeled cells). Engram reactivation was quantified as the proportion of eYFP-positive cells also expressing Fos, P(Fos+|eYFP+). The proportions of eYFP-positive and Fos-positive cells were also quantified relative to DAPI-labeled cells.

### Statistical analysis

No statistical methods were used to predetermine sample sizes, which were comparable to those used in previous studies. Mice were pseudorandomly assigned to experimental groups to achieve approximately equal group sizes. Experimenters were blinded to group assignment during data collection and quantification.

LA engram reactivation across retention intervals was analyzed using one-way ANOVA. LA tone-evoked freezing was analyzed using two-way repeated-measures ANOVA with retention interval and tone period (pre-tone versus tone) as factors. LA optogenetic inhibition and DG optogenetic activation were analyzed using two-way repeated-measures ANOVA with retention interval and photostimulation (BL− versus BL+) as factors. LA inhibition controls were analyzed using two-way repeated-measures ANOVA with control group and photostimulation as factors. DG home-cage control data were analyzed using a paired t-test. The proportions of eYFP-positive and Fos-positive LA neurons were analyzed using one-way ANOVA.

Statistical analyses were performed in R using the afex package. Post hoc comparisons were corrected for multiple testing using the Holm procedure or Dunnett’s test, as appropriate. All statistical tests were two-sided, and statistical significance was set at P < 0.05. For all behavioral and engram reactivation analyses, n represents the number of individual mice (biological replicates).

## Data availability

The data supporting the findings of this study will be made publicly available in an online repository upon publication. Source data will be provided for all quantitative analyses.

## Acknowledgements

We thank Armaan Fallahi and Sungmo Park for assistance with surgeries, Alex Jacob for statistical analyses, and Antonietta De Cristofaro, Daisy Lin and Mika Yamamoto for technical support. This work was supported by grants from the Natural Sciences and Engineering Research Council of Canada (NSERC) to S.A.J. and P.W.F. (RGPIN-2022-03520).

## Author contributions

A.J.R., A.G., S.A.J. and P.W.F. conceived and designed the study. A.J.R. performed the lateral amygdala experiments, and A.G. performed the dentate gyrus experiments. P.W.F. wrote the original manuscript, with revisions and input from all authors. S.A.J. and P.W.F. supervised the research. All authors reviewed and approved the final manuscript.

## Competing interests

The authors declare no competing interests.

**Extended Data Fig. 1.**
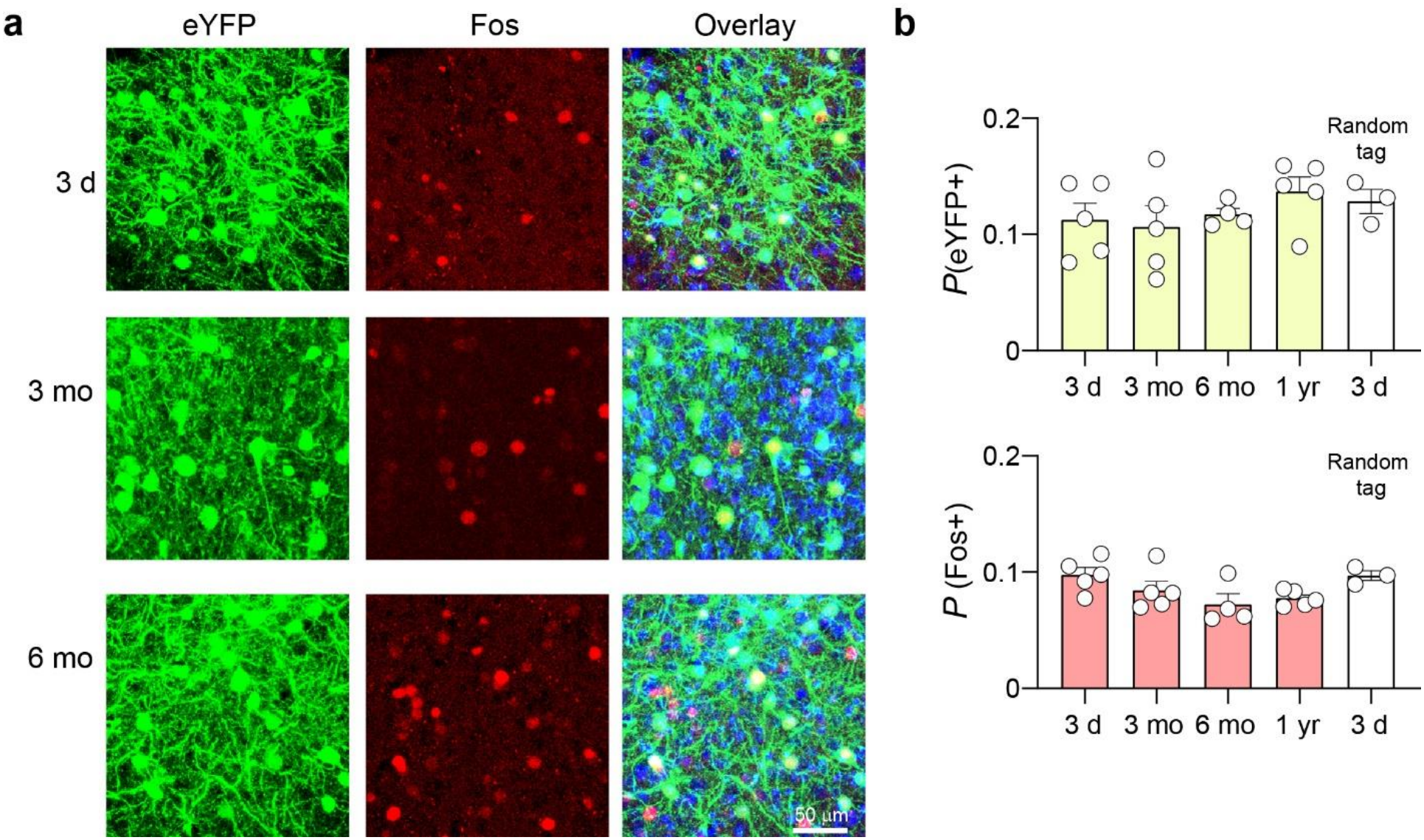
LA engram tagging and retrieval-induced Fos expression across retention intervals. **a**, Representative LA images at 3 d, 3 mo, 6 mo and 1 yr after conditioning showing training-tagged neurons (eYFP, green), retrieval-induced Fos (red) and DAPI (blue). Scale bar, 50 µm. **b**, Proportion of LA cells labeled during training (*P*(eYFP+|DAPI+)) and expressing Fos following retrieval (*P*(Fos+|DAPI+)) across retention intervals, including mice in which LA principal neurons were randomly labeled with eYFP (control). The proportion of eYFP-positive cells did not differ across groups (one-way ANOVA, F(4,17) = 0.70, P = 0.60). Fos expression varied modestly across groups (one-way ANOVA, F(4,17) = 3.00, P = 0.05). Sample sizes: 3 d, n = 5; 3 mo, n = 5; 6 mo, n = 4; 1 yr, n = 5; control, n = 3. Error bars indicate SEM. Each n represents an individual mouse.

